# Neuronal IP_3_ receptor signaling shapes lifespan by remodeling chromatin and transcriptional programs in *Drosophila*

**DOI:** 10.64898/2026.11.30.770273

**Authors:** Jasmine Kaur Dhall, Nandashree Kasturacharya, Sundarraj Nidharshan, Syed Kavish Nizami, Sakshi Shigvan, Dimple Notani, Gaiti Hasan

## Abstract

Receptor-stimulated hydrolysis of PIP₂ generates IP₃, which binds to and opens the endoplasmic reticulum-localised IP₃ receptor (IP₃R) to release intracellular Ca²⁺. In neurons this pathway transduces signals from neuromodulators and neuropeptidergic hormones, and is known to act both acutely, on neuronal excitability and neuromodulator release, and chronically, on gene expression. How IP₃R-mediated Ca²⁺ release in neurons signals to the genome, and what the long-term consequences are for brain function, remain unclear. Here we show that adult *Drosophila* brains from the viable IP₃R hypomorph *itpr^ku^* are morphologically normal yet transcriptionally reorganised, with reduced expression of genes encoding neuropeptides, transmembrane channels and transcriptional regulators, and elevated expression of innate immune effectors. ATAC-seq revealed a widespread increase in chromatin accessibility at promoters and enhancers, enriched for Zeste and Trl/GAF motifs; strikingly, accessibility was broadest at the promoters of down-regulated genes, uncoupling open chromatin from transcriptional output. Mechanistically, *itpr^ku^* brains exhibit reduced expression of the H3K36 methyltransferase Set2, a global reduction in H3K36me3 across gene bodies, and increased RNA Polymerase II CTD Ser2 phosphorylation, consistent with impaired transcription elongation. Accordingly, long genes which depend disproportionately on H3K36me3 and are enriched for synaptic and neurotransmission functions were preferentially down-regulated, a signature of the ageing brain. *itpr^ku^* animals are short-lived, and lifespan was rescued by pan-neuronal expression of either an *itpr^+^* transgene or *Set2*. IP₃R-mediated Ca²⁺ release therefore sustains a Set2–H3K36me3 axis that couples chromatin accessibility to productive transcription in the adult brain, antagonising an ageing-like transcriptional decline.

## Introduction

Neuromodulators and a range of neuro-peptidergic hormones (Landgraf and Neumann, 2004) are extracellular stimuli that can generate IP_3_ (Inositol 1,4,5 - trisphosphate) as a second messenger in neuronal cells by activating their cognate membrane receptors (Hernandez-Lopez et al., 2000; Hasan and Sharma, 2020). IP_3_ binds to the endoplasmic reticulum (ER) localised IP_3_ Receptor (IP_3_R), a ligand gated calcium channel resulting in the release of ER-Ca^2+^ (Taylor and Potter, 1990; Bootman and Berridge, 1995). The IP_3_ receptor thus plays a pivotal role in downstream Ca^2+^ signalling cascades and regulating intracellular Ca^2+^ homeostasis in multiple cell types including neurons (Ryglewski et al., 2007; Groschner, 2023; Hasan, 2024). In *Drosophila,* mutations in the IP_3_R affect growth (Agarwal et al., 2009), flight (Banerjee et al., 2004; Sharma and Hasan, 2020) and metabolism (Subramanian et al., 2013; Jayakumar et al., 2018). Several of these studies were performed in a heteroallelic viable IP_3_R mutant referred to as *itpr^ka1091/ug3^* (*itpr^ku^* ; Figure1A; Joshi et al., 2004) where Ca^2+^ release through the IP_3_R is reduced, but not absent, when measured in primary neurons (Banerjee et al., 2006). Interestingly, different phenotypes associated with *itpr^ku^* can be rescued by different subsets of neurons that include glutamatergic neurons (Jayakumar et al., 2018), aminergic neurons (Banerjee et al., 2004, Sadaf et al., 2015) and the insulin producing medial neurosecretory neurons (Subramanian et al., 2013). Further investigations using cell-specific methods demonstrated that IP_3_-mediated Ca^2+^ release exerts acute effects on neuronal function through regulating neuromodulator release (Sharma and Hasan, 2020) as well as chronic effects through changes in gene expression (Jayakumar et al., 2018). Chronic effects of reduced IP_3_-mediated Ca^2+^ release are of interest in a broader context because the neurodegenerative disease SCA15 is caused by loss of one copy of *ITPR1*, the gene encoding the neuronal enriched IP_3_R1 (Marelli et al., 2011; Hasan and Sharma, 2020). In this study we demonstrate that reduced longevity of *itpr^ku^* animals is due to neuronal malfunction that arises from changes in gene expression and no obvious developmental or morphological abnormalities. Genes encoding multiple neuropeptides, transcription factors and membrane channels are downregulated, whereas certain immune response genes are upregulated. Our data demonstrate that Ca^2+^ release through the IP_3_R helps maintain appropriate chromatin accessibility and expression of neuronal genes, in turn essential for healthy adult brain function.

## Results

### Reduced longevity of IP_3_R mutants arises from brain malfunction

In order to study the chronic effects of reduced IP_3_R function we measured longevity in an adult *Drosophila* IP_3_R heteroallelic mutant strain of *itpr^ug3^* and *itpr^ka1091^* or *itpr^ku^* (Figure 1A). In comparison with the genetic background in which *itpr* mutants were generated (*Canton S* or *CS;* Joshi et al., 2004) we observed a significantly lower survival probability of *itpr^ku^* (Figure 1B; Supplementary Table 1). Importantly, survival of *itpr^ku^* was rescued close to *CS* by pan-neuronal expression, using *elavGAL4,* of a wildtype *itpr^+^* transgene (*UASitpr^+^*). Because cumulative mutations over several generations can effect survival to a significant extent, we tested survival probability in out-crossed *itpr^ku^* strains generated with either *elavGAL4* or *UASitpr^+^*. Though the two outcrossed strains of *itpr^ku^* exhibit better viability then *itpr^ku^* alone, their survival probability was significantly reduced as compared with *CS* and the appropriate genetic controls (Figure 1C; Supplementary Table 2). Thus, attenuated Ca^2+^ release through the IP_3_R in the central nervous system leads to reduced adult lifespan.

**Figure 1:**
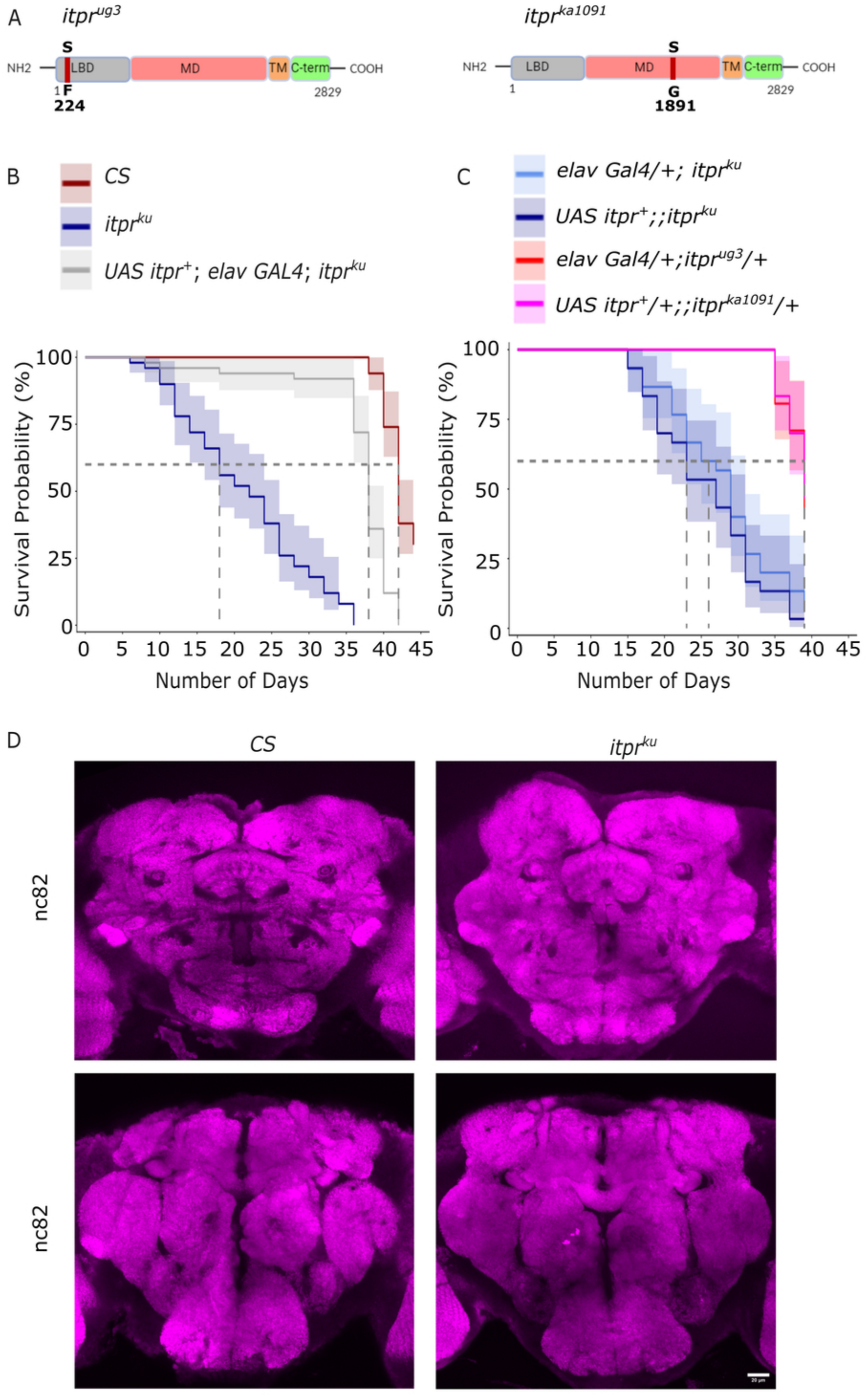
**Reduced lifespan in in *itpr^ku^*** A) Schematic of point mutations in the *Drosophila* IP_3_ receptor in the ligand binding (*itpr^ug3^*) and modulatory domains (*itpr^ka1091^*). B) Kaplan meier plots for survival analysis to estimate the probability of death, as a measure of lifespan in *CS*, *itpr^ku^* and the neuronal rescue strain *UASitpr*^+^; *elavGal4*; *itpr^ku^*. Specific p-values are presented in Supp Table 1) Kaplan meier survival analysis to estimate the probability of death, as a measure of lifespan in appropriate genetic controls as indicated. Specific p-values are presented in Supp Table 2) Immunostaining with the presynaptic marker anti-bruchpilot (nc82) in brains of *CS* and *itpr^ku^* shown from two different confocal stacks.

To understand why the IP_3_R is required for survival we began by analysing overall brain morphology. For this purpose we obtained confocal images of central brains from *CS* and *itpr^ku^* animals, aged 25 days, after immunostaining with a presynaptic marker (anti-bruchpilot; Hofbauer et al., 1991). As evident in figure 1D, the morphology and synaptic density of *itpr^ku^* brains appeared normal indicating that there are no obvious developmental abnormalities in *itpr^ku^* central brains and their neural architecture remains similar to *CS*.

### Gene expression is altered in *itpr^ku^* mutant brains

The absence of observable morphological changes in aged *itpr^ku^* brains suggested deficient neuronal function possibly arising due to altered gene expression. IP_3_R function in *Drosophila* and mammalian neurons is closely associated with Store-operated Ca^2+^ entry (SOCE) through the STIM/Orai channel (Chakraborty et al., 2016, Chakraborty et al., 2023). Regulation of gene expression by Ca^2+^ signals arising from activation of IP_3_-mediated Ca^2+^ release and SOCE is well documented in non-excitable cells (Rao et. al, 1997; Oh-hora et al., 2008), but less well understood in excitable cells like neurons. To investigate if gene expression is indeed altered in *itpr^ku^* brains, we performed RNAseq experiments with dissected brains from controls (*CS*) and mutants (*itpr^ku^*). We identified 373 up-regulated and 262 down-regulated genes, in *itpr^ku^* in comparison to *CS* from a total of four replicates with a log2 fold change of +/- 1 (Figure 2A; p<0.05). Gene ontology analysis for downregulated genes (Figure 2B and Supplementary Figure 2B) showed significant enrichment for transmembrane components (Figure 2C). Among these a subset are related to voltage gated potassium channel activity, changes in which are likely to affect membrane excitability. A significant subset of downregulated genes encode neuropeptides (Figure 2C) known to modulate a range of physiological functions including feeding, osmoregulation and cardiovascular function (Nassel and Zandawalla, 2019 and 2022). A set of transcription regulators also exhibit lower expression including Set2 (Figure 2C), a Histone 3 Lysine 36 methyltransferase in *Drosophila* (Bell et al., 2007). In earlier studies we identified Set2 as a key effector of IP_3_ mediated Ca^2+^ release (Mitra et al., 2021) and Store-operated Ca^2+^ entry (Mitra et al., 2024) in specific neuronal subsets from larval and adult brains. Gene ontology analysis of up-regulated genes showed significant enrichment for several biological processes including ATP binding and innate immune response (Figure 2D and Supplementary Figure 2A and 2C).

**Figure 2:**
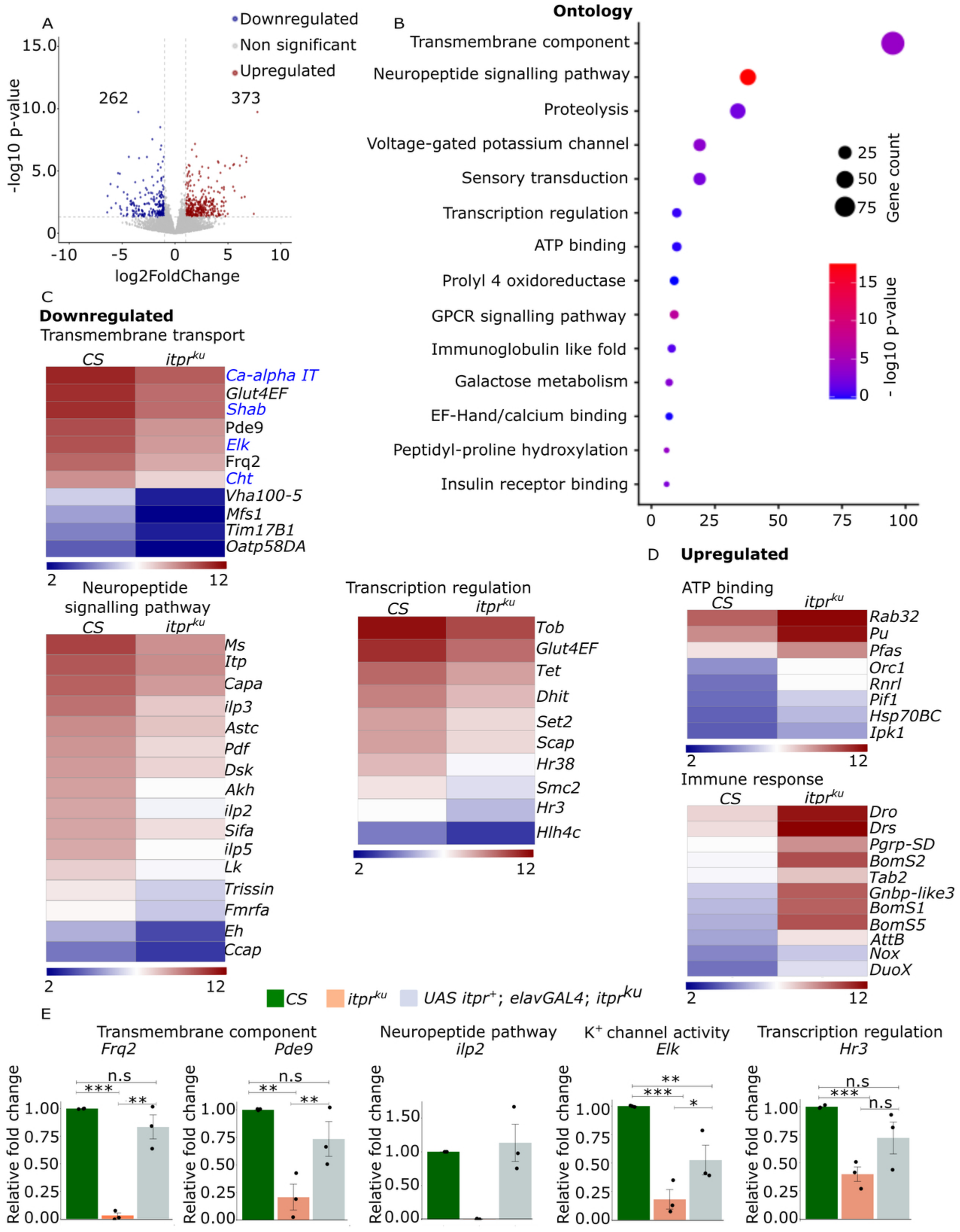
Dysregulation of gene expression in mutant IP_3_R brains. A) Volcano plot of differentially expressed genes (DEGs) in *itpr^ku^* mutant brains. DEGs with log2 fold change of ≥+1 are coloured as red (upregulated, 373) and with a log2 fold change ≤ -1 as blue (downregulated, 262) with a p-value of ≤0.05. Unchanged genes are shown in grey (n=4). B) Dot plot, using clusterprofiler, showing gene ontology (top14) of significantly downregulated (log2 fold change <-1 and p</= 0.05) genes. C) Heatmap showing log2 of mean expression of genes in *CS* and *itpr^ku^* from selected ontologies obtained from ontology analysis of downregulated genes. D) Heatmap showing log2 of mean expression of genes in *CS* and *itpr^ku^* from selected ontologies obtained from ontology analysis of upregulated genes. E) Bar plots showing relative fold change in comparison with expression of *Rp49* expression, obtained from qPCR (n=3) of selected genes from ontology lists of downregulated genes in *CS*, *itpr^ku^* and *elavGal4; itpr^ku^*. Note: One-tailed homoscedastic t-test was used to compute the p-values for examination of difference in mRNA levels between respective genotypes and p-values are as follows * <0.05, ** <0.01 and ***<0.001. Specific p-values are presented in Supp Table 3

Next we chose a set of genes from some of the gene ontology terms related to downregulation and validated their expression in brains dissected from *itpr^ku^* animals (Figure 2E and Supplementary Figure 2D). Significant downregulation was obtained in all genes tested. Pan-neuronal expression of the *itpr^+^* transgene was tested for a subset of downregulated genes (Figure 2E). Significant rescue was observed for four out of the five genes tested, suggesting that gene expression changes are a direct consequence of mutations in the IP_3_R and not a consequence of accumulated genetic diversity in *itpr^ku^*. In the context of the reduced life-span of *itpr^ku^* the reduced and subsequently rescued expression of RNA encoding insulin-like peptide 2 (Ilp2; Figure 2C and 2E) was of particular interest. Reduced insulin signaling has been associated with *Drosophila* longevity (Gronke et al., 2010). The downregulation of Ilp2, Ilp3 and Ilp5 expression in *itpr^ku^* animals (Figure 2C, 2E and Supplementary Figure 2D) suggests a compensatory mechanism that supports viability of *itpr^ku^*. In contrast, the upregulation of immune responsive genes (Attacin A, Attacin D and BombC1; Figure 2D), that express in immune cells such as glia, indicates neuroinflammation, possibly leading to a reduced life span (see discussion). Overall, these data suggest that the compromised life span of IP_3_R mutants arises from changes in neuronal gene expression that effect multiple critical cellular mechanisms including neuropeptidergic modulation of physiology, membrane excitability and inflammation. Next we investigated molecular mechanism(s) underlying changes in gene expression due to attenuated IP_3_R function in *itpr^ku^*.

### IP_3_ receptor mutations promote genome-wide increased chromatin accessibility in *Drosophila* brain tissues

Previous studies have established that Ca²⁺ signals arising from neuronal activity regulate gene expression in both vertebrates and invertebrates (Billia et al., 1992; Telese et al., 2015; Chen et al., 2016, Young et al., 2024). Ca²⁺ has also been shown to influence chromatin condensation across large chromatin domains (Grabowska et al., 2022), suggesting that Ca²⁺ signaling may regulate gene expression, in part, through changes in chromatin organization. To investigate how IP_3_R-mediated Ca²⁺ release influences neuronal gene regulation, we examined chromatin accessibility in the brains of 2–5 day-old *Canton S* (*CS*) and *itpr^ku^* mutant flies by performing ATAC-seq using biological replicates (Supplementary Figure 2A). High-confidence peaks reproducibly detected across the two independent biological replicates were used for all subsequent analyses.

Genome-wide analysis revealed a significant overall increase in chromatin accessibility in *itpr^ku^* brains compared with *CS* controls (Figure 3A). We identified 7,864 peaks with increased accessibility in *itpr^ku^* (*gained* sites), while 10,164 peaks were shared between *CS* and *itpr^ku^* (*retained* sites). In contrast, 1,096 peaks detected in *CS* were no longer accessible in *itpr^ku^* (*lost* sites; Figure 3A). We next examined the genomic distribution of these accessibility changes. A majority of ATAC-seq peaks in both *CS* and *itpr^ku^* brains mapped to promoters and putative enhancers, including distal intergenic and intronic regions (Supplementary Figure 2A). Promoters were defined based on annotated *Drosophila* promoters in the UCSC dm6 assembly. Consistent with the genome-wide increase in accessibility, *itpr^ku^* brains showed increased ATAC-seq signal at 3,995 promoters, whereas only 159 promoters exhibited a loss of accessibility (*lost* sites; Figure 3A; Supplementary Figure 2B).

**Figure 3:**
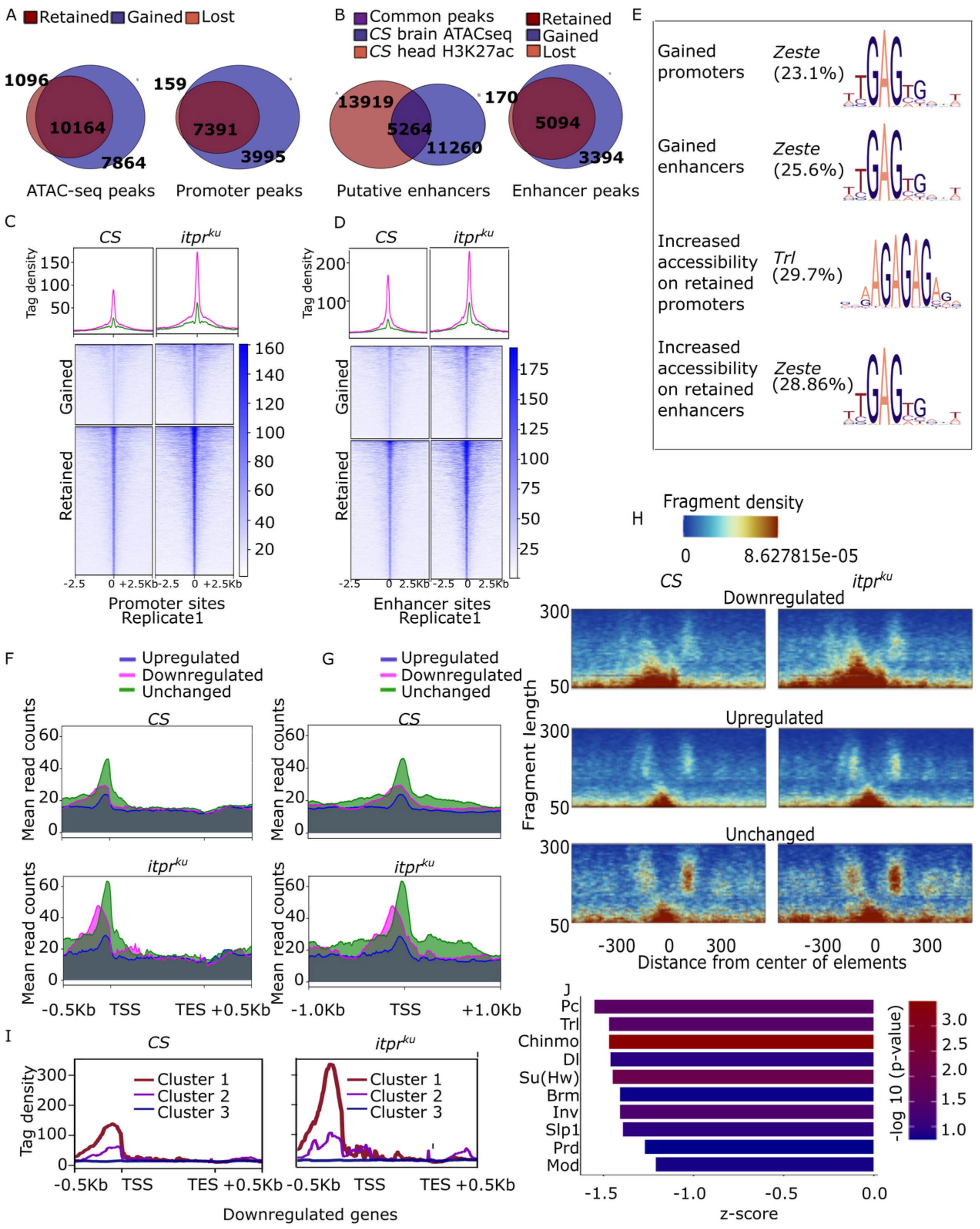
Downregulated genes exhibit increased chromatin accessibility. A) ATACseq peaks depicted in a Venn diagram show gain of 7864 accessible peaks, loss of 1096 peaks and 10164 common/retained peaks in *itpr^ku^* mutant when compared with *CS* (n=2). The second Venn plot shows ATAC-seq peaks (n=2) conforming on promoters and present only in CS (lost – 159), present in *CS* and *itpr^ku^*^,^ retained (7391) and present only in *itpr^ku^*, gained (3995). Promoter regions were annotated (-0.5 to +0.5Kb from TSS. B) ATACseq peaks on putative enhancers in CS head tissue depicted in a Venn diagram (left), show 5264 enhancers from the 13919 peaks identified by a previous study of H3K27ac peaks (see methods) in *CS* head (GSM1147473). ATAC-seq peaks conforming on enhancers and present only in CS, lost (170), present in *CS* and *itpr^ku^*, retained (5094) and present only in *itpr^ku^* , gained (3394). C) Heatmap showing the chromatin accessibility signal (read density) for ±2.5 kb windows from peak centres on promoters clustered on the basis of gain of peaks, and retained/common peaks in *CS* and *itpr^ku^* for replicate 1. D) Heatmap showing the chromatin accessibility signal (read density) for ±2.5 kb windows from peak centres on enhancers clustered on the basis of gain of peaks, and retained/common peaks in *CS* and *itpr^ku^* for replicate 1. E) Motif analysis using MEME Suite on gained and retained promoter and enhancer peaks. F) Metaprofile of chromatin accessibility signal (read density) on upregulated, downregulated and unchanged set of genes in *CS* and *itpr^ku^*, (log2 fold change between -0.02 to +0.02 and p-value >/= 0.05). The *x*-axis presents genomic distance and the *y*-axis represents peak enrichment. G) Metaprofile of chromatin accessibility signal (read density) on promoter regions (-0.5 to +0.5Kb from TSS) of upregulated, downregulated and unchanged (log2 fold change between -0.02 to +0.02 and p-value >/= 0.05) set of genes in *CS* and *itpr^ku^*. The *x*-axis presents genomic distance and the *y*-axis represents peak enrichment. H) V- plot showing nucleosome free region (NFR) and shift in NFR on downregulated, upregulated, and unchanged set of genes in *CS* and *itpr^ku^* I) Metaprofile showing increase in chromatin accessibility signal on clusters of downregulated genes, obtained using k-means clustering of ATAC-seq signal, with cluster 1 showing maximum chromatin accessibility signal. J) Motif analysis using Flyenrichr, on set of genes obtained in cluster 1.

We next asked whether the increased chromatin accessibility extended to putative enhancer regions. To identify ATAC-seq peaks associated with enhancers, we overlapped our ATAC-seq peaks with a publicly available dataset of 13,919 H3K27ac sites, an established mark of active enhancers, identified in head tissues of *CS* (Roy et al., 2010). This analysis identified 5,264 putative enhancers in *CS* brains. Of these, 5,094 enhancer sites were retained in *itpr^ku^*, while 3,394 showed increased accessibility (*gained* sites; Figure 3B, Supplementary Figure 2B). Notably, both gained and retained sites at promoters and enhancers exhibited higher ATAC-seq signal in *itpr^ku^* brains (Figure 3C and 3D, Supplementary Figure 2B), whereas only a small proportion of promoters and enhancers showed reduced accessibility (Figure 3A and 3B). Thus, the *itpr^ku^* mutant is associated with a widespread increase in chromatin accessibility across gene regulatory regions, affecting both promoters and enhancers.

To identify putative transcription factor (TF) binding sites within gained and retained peaks at promoters and enhancers, we performed motif analysis (Figure 3E, Supplementary Figure 2C). Approximately one-quarter of the gained sites at promoters and enhancers in *itpr^ku^* were enriched for Zeste, a component of the trithorax group as well as PRC2 complex that regulates chromatin states and nuclear regulatory loops (Li and Levine, 2024). Notably, promoters with increased accessibility were enriched for Trl (trithorax-like)/GAF, a known cooperative partner of Zeste (Li et al., 2023; Li and Levine, 2024). In *Drosophila* embryos Trl/GAF functions as a looping factor that brings distal promoters and enhancers into proximity to facilitate gene expression (Li et al., 2023). Thus, the increased accessibility of chromatin regions enriched for Zeste and Trl/GAF binding sites in *itpr^ku^* suggests that IP_3_-mediated Ca²⁺ release contributes to the chromatin architecture required for appropriate gene regulation in the adult *Drosophila* nervous system. This finding is consistent with a recent study showing that store-operated Ca²⁺ entry regulates Trl/GAF activity to promote gene expression in pupal dopaminergic neurons (Mitra et al., 2024).

### Reduced IP_3_R-mediated Ca²⁺ signaling widens promoter chromatin accessibility independent of transcriptional direction

Despite the widespread increase in chromatin accessibility at gene regulatory regions in *itpr^ku^*, a substantial fraction of genes showed down-regulation, prompting us to ask how a globally permissive chromatin environment integrates with transcriptional output. Metaprofiles of ATAC-seq signal across the gene body and promoters (analyzed separately; Figures 3F and 3G) revealed markedly wider open chromatin at the promoters of downregulated (pink) and unchanged (green) genes, which widened further in *itpr^ku^*, while upregulated genes showed only a marginal increase in opening, a trend reproducible across both replicates (Supplementary Figure 3A and 3B). Metaprofiles of ATAC-seq signal across enhancers showed the same pattern (Supplementary Figure 3E). Peak width density analyses also revealed increase in the width of ATACseq peaks in *itpr^ku^* in both replicates (Supplementary Figure 3C-D).

To visualize accessibility at higher resolution, we generated V-plots (fragment-length analysis) (Figure 3H) that further supported our observation of wider ATACseq peaks. Downregulated gene promoters lacked prominent +1 and −1 nucleosomes but exhibited enhanced accessibility in *itpr^ku^* that was skewed upstream of the TSS, a shift not observed at upregulated or unchanged gene promoters. Upregulated gene promoters changed only marginally, while unchanged genes displayed well-defined +1 and −1 nucleosomes that became more pronounced in *itpr^ku^*.

Collectively, these results demonstrate that reduced IP_3_R-mediated Ca²⁺ release increases both the signal and the width of accessible chromatin differently on up, down and unchanged genes. The elevated accessibility at downregulated-gene promoters was particularly striking, given that higher chromatin accessibility is conventionally associated with increased, rather than decreased, transcription. To understand this divergence, we searched for enriched transcription factor motifs at downregulated promoters. For this analysis we performed a k-means clustering of expression-stratified promoters and identified a downregulated cluster 1 with the highest ATAC-seq signal (Figure 3I). Consistent with Figure 3C, downregulated genes promoters from cluster 1 (Figure 3J) were enriched for Polycomb-complex motifs (Pc, including Zeste), Trl, and Chinmo, suggesting that the broader accessibility upstream of the promoter may result from Polycomb protein and Trl complex recruitment, which could in turn alter the local chromatin state (Li et al., 2023). In contrast, upregulated promoters (cluster 2) were most enriched for the activator Dref (Matsukage et al., 2008; Tue et al., 2017) (Supplementary Figure 3F-G), while both upregulated and unchanged genes were enriched for boundary/insulator elements (CTCF, BEAF-32, Cp190) (Supplementary Figure 3F-I).

Together, these results support a model in which IP_3_R-mediated Ca²⁺ release normally scales chromatin accessibility to support correct transcription in the *Drosophila* brain. When this signalling is altered, downregulated-gene promoters acquire a wider, more nucleosome-organized but Polycomb/Trithorax-enriched state, uncoupling accessibility from productive transcription and driving, rather than preventing, down-regulation.

### H3K36me3 enrichment is altered in *itpr^ku^*

Next we investigated how the widened and increased chromatin accessibility at promoters of downregulated genes would affect downstream transcription elongation. Our observation that the Trl motif was enriched on highly accessible downregulated genes (cluster 1) (Figure 3J) suggested involvement of Set2, a methyltransferase that catalyses H3K36me3 on the gene bodies of actively transcribing genes to regulate elongation (Markert et al., 2025). We have previously shown that SOCE (store-operated calcium entry) activates Trl, whose key target is Set2 (Mitra et al., 2024). Consistent with this, Set2 expression was downregulated in *itpr^ku^*, as observed from our RNA-seq analysis and further validated by qRT-PCR (Figure 4A).

**Figure 4:**
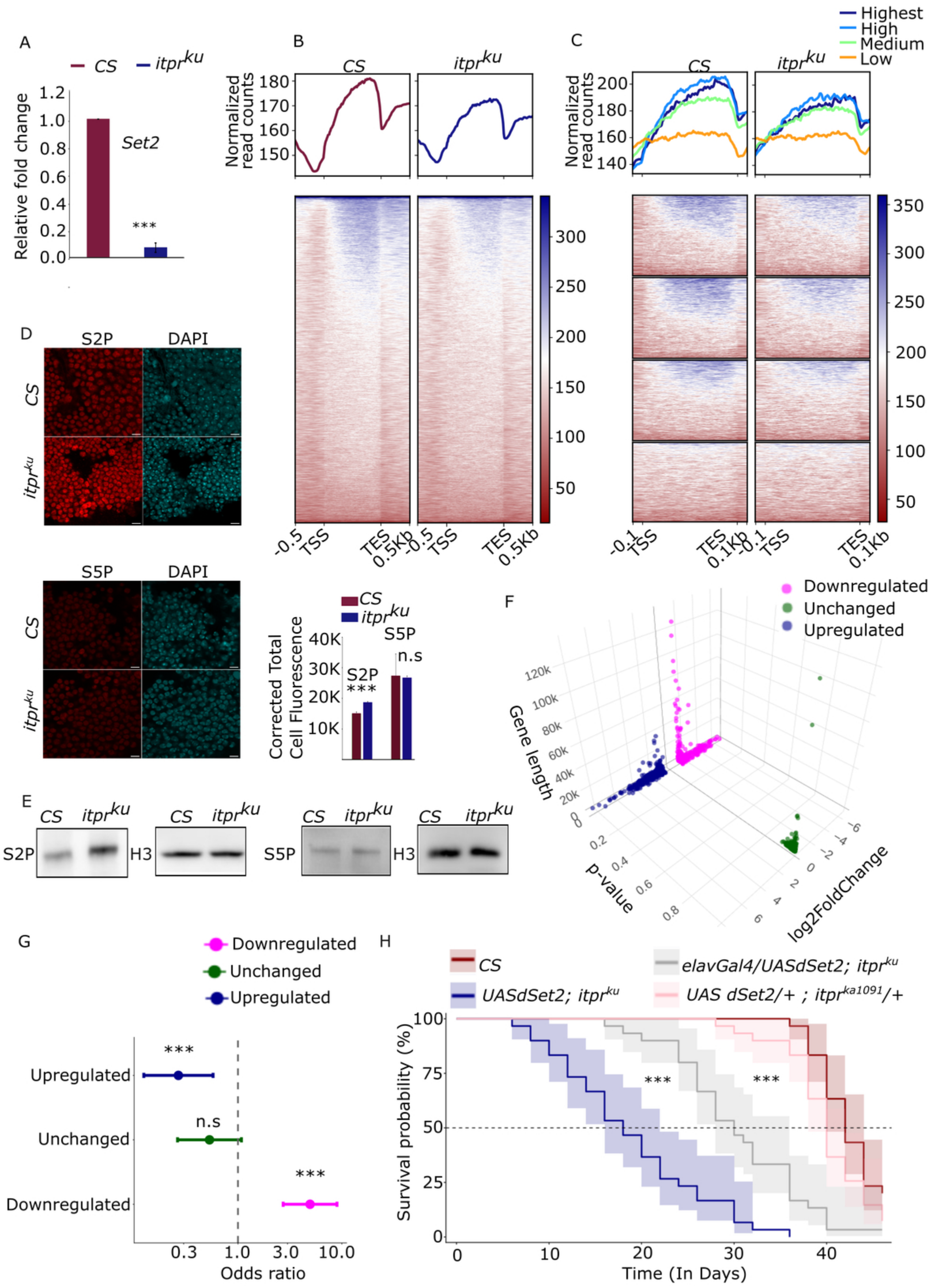
**Altered H3K36me3 in *itpr^ku^*** A) Bar plot of quantitative PCRs for *Set2* in dissected heads from *itpr^ku^* exhibit significantly reduced expression (p<0.001), as compared with control *CS* heads (n=3). One-tailed homoscedastic t-test was used to compute the p-values for examination of difference in mRNA levels between respective genotypes. p-value of <0.001 are denoted by ***. Exact p-values are given in Supplementary Table 5. B) Metaprofile and heatmap of H3K36me3 enrichment (normalized density) (n=1) from TSS to TES with -0.5 kb upstream and +0.5Kb downstream of TSS and TES respectively on all *Drosophila* transcripts in *CS* and *itpr^ku^*. C) Heatmap showing H3K36me3 enrichment (normalized read density) in *CS* and *itpr^ku^* on *Drosophila* genes ranked on the basis of basal expression in *CS* (Highest > 457, High >153.7 – 457, Moderate >31.4 – 153.6, Low < 31.4) from -0.1 kb upstream and +0.1Kb downstream of TSS and TES respectively. D) Immunostaining with antibody directed against RNA Pol II CTD S2P and RNA Pol II CTD S5P in *CS* and *itpr^ku^* brain tissue, followed by a bar plot with quantification. Specific p-values are presented in Supp Table 6. E) Western blot probed for RNA Pol II CTD S2P and RNA Pol II CTD S5P, along with H3 as control in lysates from *CS* and *itpr^ku^* dissected brains. Two sample assuming unequal variance t-test was used. p-value <0.001 is denoted by ***. F) 3-D plot showing log2fold change in expression (x-axis), p-value (y-axis) and gene length (z-axis) of significantly upregulated (blue), significantly downregulated (pink) and a set of unchanged genes (green). For this analysis genes with a log2 fold change between -0.02 to +0.02 and a p-value >/= 0.05) were taken from the RNAseq dataset shown in Figure 2. G) Forest plot showing association (odds ratio) between gene length (<15KB and >/=15Kb) and transcription output. Odds ratio (with 95% confidence interval) were calculated using Fisher’s exact test for the association between gene length (>/= 15Kb vs < 15Kb) and gene expression categories. For each comparison, the indicated expression category was tested against the remaining two categories combined as the reference group. The dashed vertical line indicates an odds ratio of 1. p< 0.001 is denoted by ***. Exact p-values are given in Supplementary Table 7. H) Kaplan-meier survival analysis to estimate the probability of death, as a measure of lifespan in (i) *CS*, (ii) *UASdSet2;itpr^ku^*, (iii) *elavGAL4/UASdSet2; itpr^ku^* and (iv) *UAS dSet2/+ ; itpr^ka1091^*/+. P-value <0.001 is denoted by ***. Exact p-values are given in Supplementary Table 8.

To assess the functional consequences of Set2 downregulation, we examined H3K36me3 enrichment in adult brain tissues from CS and *itpr^ku^* by ChIP-seq. Metaprofile analysis revealed the characteristic 5’ to 3’ enrichment across gene bodies (TSS to TES) expected of H3K36me3 deposition (Figure 4B–D). As anticipated, H3K36me3 levels correlated with gene expression in both genotypes, with higher enrichment on highly expressed genes and lower enrichment on lowly expressed genes (Figure 4D). In corroboration with Set2 downregulation, *itpr^ku^* showed a global reduction in H3K36me3, which was particularly pronounced on moderately to highly expressed genes (Figure 4B–D). This is consistent with the established link between reduced H3K36me3 deposition and increased chromatin accessibility (Simon et al., 2014) and concordant with the increased gene-body accessibility observed in *itpr^ku^* (Figure 3E and Supplementary Figure 3A).

Since H3K36me3 deposition is a co-transcriptional process, we further examined the levels of RNA Polymerase II CTD phosphorylation marks: Ser5P (associated with initiation) and Ser2P (associated with elongation). We observed a significant increase in Ser2P levels by both immunostaining and western blotting (Figure 4E–F), consistent with reports that Set2 deletion leads to elevated Pol II CTD Ser2P in *Saccharomyces cerevisiae* (Michaels et al., 2020).

It is well established across species, including *Saccharomyces cerevisiae* (Li et al., 2007), *Drosophila melanogaster* (Radman-Livaja et al., 2012), and *Mus musculus* brain tissue (Boxer et al., 2020), that longer genes are disproportionately dependent on H3K36me3 for proper transcription. This prompted us to examine whether gene length influences transcriptional dysregulation in *itpr^ku^*^.^ Strikingly, we observed a clear gene-length-dependent pattern where upregulated genes tended to be shorter, while the majority of downregulated genes were longer (Figure 4G). To quantify this relationship, we categorised genes by length (≥15 kb and <15 kb) and applied odds ratio analysis with Fisher’s exact test (Figure 4H). Longer genes were downregulated significantly more than expected by chance, while upregulated genes were enriched among shorter genes; unchanged genes showed no significant association.

Gene ontology analysis of the longer (≥15 kb) downregulated genes revealed significant enrichment for synaptic transmission, cell–cell communication, and neurotransmitter secretion (Supplementary Figure 4A), terms that have been documented in age-related proteome changes in the *Drosophila* brain (Marques et al., 2026). Notably, synaptic, cell adhesion, and neurotransmission genes have also been implicated in gene length-dependent transcription decline (GLTD) in humans, wherein longer genes accumulate transcription defects during ageing (Soheili-Nezhad et al., 2024). Among the longer downregulated genes in *itpr^ku^*, we identified the voltage-gated potassium channel gene *shab*, the epigenetic regulator *Tet*, and importantly, *Lgr4* and *5HT-1A* (Supplementary Table 9), genes whose reduced expression has been reported to shorten lifespan in *Drosophila* (Miao et al., 2024; Luo et al., 2012). These findings prompted us to test whether restoring Set2 expression could rescue the reduced lifespan of *itpr^ku^* mutants. Notably, pan-neuronal overexpression of Set2 resulted in a significant extension of lifespan (Figure 4I), directly linking the epigenetic axis of IP_3_R–calcium–Set2–H3K36me3 to organismal longevity.

Taken together, our findings reveal that IP_3_ receptor-mediated Ca^2+^ signalling regulates H3K36me3 enrichment and drives gene length-dependent transcriptional dysregulation, contributing to the reduced lifespan of *itpr^ku^* mutants. Critically, pan-neuronal restoration of Set2 can partially rescue this phenotype, underscoring the functional importance of this epigenetic mechanism in neuronal ageing.

## Discussion

IP_3_R-mediated release of ER Ca²⁺ is generally regarded as an acute modulator of neuronal output. Here we show that in the adult *Drosophila* brain this pathway also carries a chronic, chromatin-level function. Brains of the viable heteroallelic hypomorph *itpr^ku^* show no detectable developmental or architectural deficit, yet their gene-regulatory landscape is profoundly reorganised; chromatin accessibility is gained widely at promoters and enhancers, Set2 expression and H3K36me3 are reduced, bulk Pol II CTD Ser2P is elevated and transcriptional output is biased by gene length where long genes are down-regulated, short genes are up-regulated. The downregulated set encodes neuropeptides, voltage-gated ion channels, and synaptic regulators; the upregulated set is characterised by innate immune effectors. Pan-neuronal expression of either *itpr^+^* or *Set2* extends the shortened lifespan of *itpr^ku^*^,^ placing an IP_3_R–Ca²⁺–Set2–H3K36me3 axis upstream of organismal longevity.

## Chromatin accessibility is uncoupled from productive transcription

The most counter-intuitive feature of the *itpr^ku^* genomic landscape is that promoters of downregulated genes are the most accessible class, and widen further in the mutant (Figures 3E–H). Increased chromatin accessibility is conventionally interpreted as a permissive state for transcription (Klemm et al., 2019); our data demonstrate that this relationship breaks down when IP_3_R-mediated Ca²⁺ signalling is compromised, and that accessibility and transcriptional output can be fundamentally uncoupled.

Two non-exclusive mechanisms account for this divergence. First, in contrast to the sharpened nucleosomal architecture at unchanged genes, the accessibility gained at downregulated promoters is skewed upstream of the TSS and is accompanied by absence of well-positioned +1/−1 nucleosomes. Broad, poorly phased accessibility of this kind is characteristic of occupancy by large regulatory complexes rather than of engaged initiation. The motif composition at these promoters includes binding sites for Polycomb-group factors such as Zeste, together with Trl/GAF and Chinmo thus supporting this interpretation. Trl/GAF displaces nucleosomes and opens chromatin independently of whether the associated gene is transcribed, while Zeste partitions between trithorax- and PRC2-associated activities. The co-enrichment of both factors is reminiscent of the "bivalent" chromatin states described in mammalian stem cells and neurons (Bernstein et al., 2006; Voigt et al., 2013), where genes are held in a poised but non-productive configuration. We therefore favour a model where *itpr^ku^* promoters are rendered open but transcriptionally inert, held by PcG/Trl complexes whose activating function requires a Ca²⁺-dependent input that the mutant cannot supply. This is continuous with our demonstration that store-operated Ca²⁺ entry licenses Trl/GAF activity in pupal dopaminergic neurons (Mitra et al., 2024), and implies that Trl occupancy and Trl activity are separable steps, only the second of which is Ca²⁺-dependent. In contrast, upregulated promoters are enriched for the transcriptional activator Dref, and both upregulated and unchanged promoters carry boundary/insulator elements (CTCF, BEAF-32, Cp190), reflecting a distinct regulatory logic that is less dependent on Ca²⁺-gated Trl activity.

Second, part of the accessibility gain is likely a downstream consequence of H3K36me3 loss. H3K36me3 recruits deacetylase and compaction activities across transcribed gene bodies, and its removal increases accessibility and permits cryptic intragenic initiation (Simon et al., 2014). The increased gene-body accessibility in *itpr^ku^* (Figure 3E) is the expected signature of this loss. The promoter-proximal, motif-structured gain is thus plausibly upstream of the transcriptional change, and the gene-body gain downstream of it indicating an order of events that might be resolved by acute, reversible manipulation of Set2. Together, these data suggest that IP_3_R-mediated Ca²⁺ release is required to maintain a chromatin architecture in which accessibility is correctly scaled to transcriptional output. When this signal is lost, chromatin opens aberrantly and unproductively, thus widening access while degrading the capacity to convert that access into full-length transcripts.

## A Ca²⁺-dependent set point for transcription elongation

Our data delineate a molecular pathway through which IP_3_R-mediated Ca²⁺ release supports productive elongation. Store-operated Ca²⁺ entry is closely coupled to IP_3_R activity (Chakraborty et al., 2016, 2023) and activates Trl/GAF, whose key transcriptional target includes Set2 (Mitra et al., 2024). Set2 is the sole H3K36 methyltransferase in *Drosophila*, depositing H3K36me3 co-transcriptionally across the gene bodies of actively transcribed genes (Strahl et al., 2002; Bell et al., 2007). In *itpr^ku^* brains, Set2 is transcriptionally downregulated, accompanied by a global reduction in H3K36me3, particularly pronounced on moderately to highly expressed genes. This is in turn associated with a significant increase in Pol II CTD Ser2P, mirroring the effect of SET2 deletion in *S. cerevisiae* (Michaels et al., 2020).

The increase in Ser2P alongside reduced gene expression initially appears paradoxical, and we offer its interpretation as a hypothesis these data motivate rather than establish. The simplest account is that Pol II accumulates in the Ser2P-marked elongating state because it transits gene bodies more slowly or with reduced processivity, stalling rather than completing transcripts, possibly due to impaired recruitment of elongation factors or failure to engage a compacted chromatin template (Fuchs et al., 2014; Dronamraju et al., 2018). Because immunostaining and western blotting report total Ser2P, they cannot separate a genuine elongation defect from redistribution of Pol II along genes; direct measurement of Pol II occupancy across gene bodies will be required to distinguish these possibilities. Nonetheless, our data support that IP_3_R-mediated Ca²⁺ release sets a transcriptional set point in neurons, in part by sustaining Set2 expression and through H3K36me3, both restraining promiscuous chromatin opening and supporting elongation through long transcription units. Thus reducing IP_3_-mediated Ca²⁺ release does not silence the genome in neurons; it detunes it (Figure 5).

**Figure 5:**
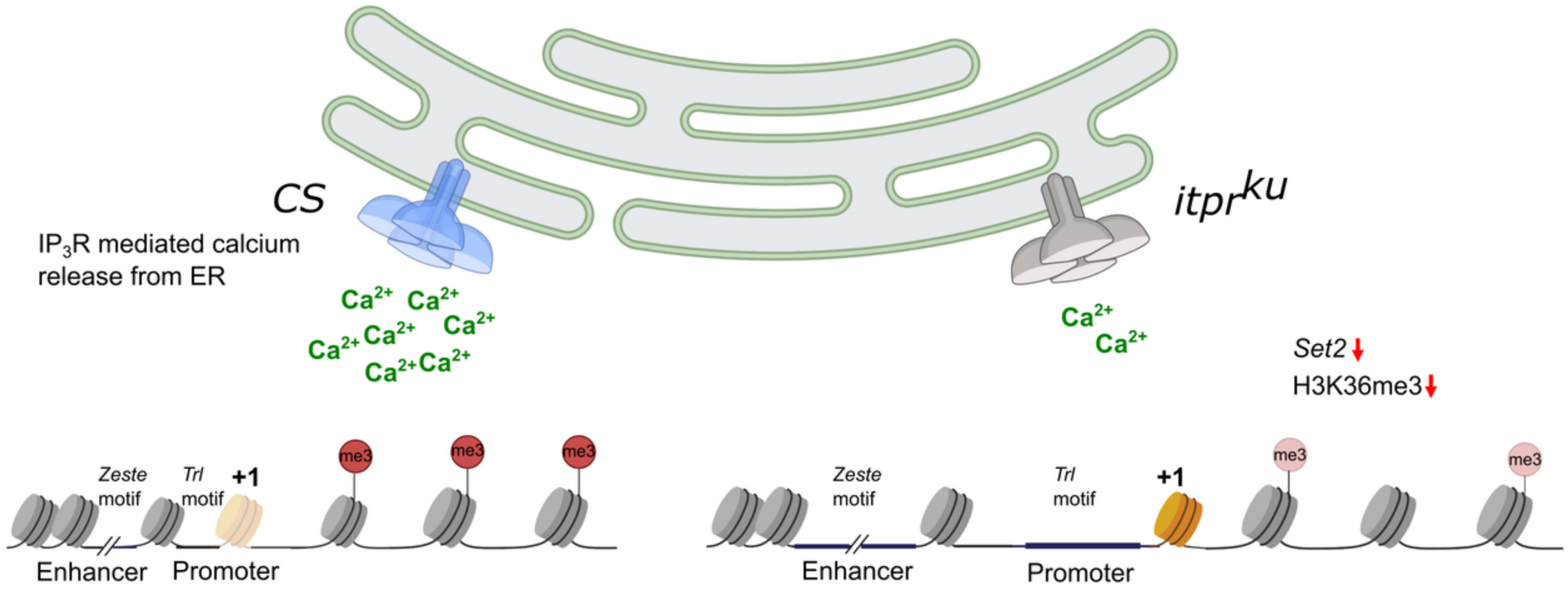
IP_3_R mediated Ca^2+^ release defines a Ca²⁺-dependent set point for neuronal gene expression and transcription elongation.

## Convergence with the ageing brain

The transcriptional signature of *itpr^ku^* resembles that of an aged brain. Gene length-dependent transcription decline (GLTD) has been documented in ageing of *S. cerevisiae* (Li et al., 2007), *Drosophila melanogaster* (Radman-Livaja et al., 2012), mouse brain (Boxer et al., 2020), and human brain (Soheili-Nezhad et al., 2024). The long downregulated genes in *itpr^ku^* are enriched for synaptic transmission, cell–cell communication, and neurotransmitter secretion that are precisely the categories documented as declining in the ageing *Drosophila* brain proteome (Marques et al., 2026). The mechanistic basis for this length dependency is well understood: H3K36me3 deposition is a processive, co-transcriptional event, and longer genes require sustained elongation competence. When H3K36me3 is reduced, the cumulative deficit in co-transcriptional chromatin compaction is greater over a longer template, making long genes disproportionately vulnerable. Individual long downregulated genes, such as *shab* which regulates membrane excitability, the epigenetic regulator *Tet* and *Lgr4* and *5HT-1A*, whose reduced expression directly shortens lifespan in *Drosophila* (Miao et al., 2024; Luo et al., 2012) reinforce this ageing connection.

The upregulated gene set carries the complementary hallmark of ageing, including shorter genes, and strong enrichment for innate immune effectors like *Attacin A, Attacin D*, and *BomBc1* that are predominantly expressed in glia. Chronic antimicrobial peptide induction in *Drosophila* is a reproducible transcriptional correlate of age-dependant neuroinflammation (Hanson and Lemaitre, 2020 and 2023). More recently, *Drosophila* innate immune peptides have been implicated in the regulation of sleep, and altered sleep patterns are also a hallmark of the ageing brain (Kumar et al., 2025). The co-occurrence of dampened neuronal activity and immune gene induction in *itpr^ku^* mirrors the dual transcriptomic signature of ageing brains, and we read the shortened lifespan of *itpr^ku^* not as the consequence of any single mis-expressed gene but as the aggregate cost of a prematurely aged neuronal transcriptome.

The insulin-like peptides are an instructive exception to this pattern. *Ilp2*, *Ilp3* and *Ilp5* are all downregulated in *itpr^ku^*, yet reduced insulin/IGF signalling normally extends fly lifespan (Gronke et al., 2010). The parsimonious reading of this observation is a compensatory response, where lowered ILP output partially offsets an otherwise more severe survival deficit, consistent with the medial neurosecretory cells being one of the neuronal subsets in which *itpr^+^* rescues *itpr^ku^* phenotypes (Subramanian et al., 2013).

## Implications for human disease

The lifespan rescue by pan-neuronal Set2 overexpression (Figure 4I) indicates that the H3K36me3 arm of this programme is rate-limiting for longevity rather than a bystander. This result demonstrates that Set2, the downstream epigenetic effector of the IP_3_R–Ca²⁺ axis, is an important component of the longevity defect, and raises the possibility that interventions restoring H3K36me3 in ageing neurons could broadly benefit neuronal function and organismal longevity, independent of the upstream Ca²⁺ signal. This idea is consistent with emerging evidence that H3K36me3 is a key determinant of transcriptional fidelity during ageing across species (Pu et al., 2015; Kramer et al., 2023).

Haploinsufficiency of human *ITPR1* causes SCA15, and IP_3_R dysregulation has been reported across several late-onset neurodegenerative conditions (Mattson, 2010; Kania et al., 2017; Hasan and Sharma, 2020; Kovacs et al., 2021). Our results suggest how a chronic, sub-maximal reduction in ER Ca²⁺ release, expected in a hypomorph or heterozygote rather than a null, could drive progressive neuronal decline without overt developmental pathology, by relaxing chromatin while eroding elongation of long genes, required for neuronal function. That the human Set2 orthologue SETD2 is itself a neurodevelopmental disease gene places both ends of this axis in the same clinical space (Chen et al., 2021). Future studies examining H3K36me3 levels and gene length-dependent transcription in ITPR1 haploinsufficient or SCA15 patient-derived neurons may reveal whether the IP_3_R–Set2–H3K36me3 axis is a conserved and a therapeutically tractable pathway in human neurodegeneration.

## Conclusions

We propose that IP_3_R-mediated Ca²⁺ release is required continuously in the adult brain to couple chromatin accessibility to productive transcription elongation via the TRL/GAF–Set2–H3K36me3 axis. When this coupling functions at a sub-optimal level, as in *itpr^ku^*, or potentially in ageing neurons where Ca²⁺ homeostasis is progressively disrupted, chromatin opens broadly but unproductively at the promoters of long neuronal genes, H3K36me3 is depleted across their bodies, Pol II stalls, and a gene length-biased, ageing-like transcriptome emerges that limits lifespan. Restoring Set2 in neurons is sufficient for partial rescue of organismal longevity, identifying H3K36me3 maintenance as a key node downstream of neuronal Ca²⁺ signalling and a candidate target for interventions against age-related neuronal decline.

## Material and Methods

### Fly rearing and stocks

*Drosophila* strains were reared on standard cornflour agar media consisting of 80 g corn flour, 20 g glucose, 40 g sugar, 15 g yeast extract, 4 ml propionic acid, 5 ml *p*-hydroxybenzoic acid methyl ester in ethanol, 5 ml ortho butyric acid in 1l at 25°C. *Canton S* (*CS*) flies were obtained from the Bloomington stock center and used as wild-type control in all the experiments. *itpr^ku^* served as the heteroallelic mutant. *itpr^ku^* was generated by crossing *itpr^ug3^* virgin female flies and *itpr*^ka1091^ male flies. Both *itpr* mutants- *itpr*^ug3^ and *itpr*^ka1091^ were generated previously in the lab, using ethyl methanesulfonate (EMS) (Joshi et al., 2004). *UAS itpr^+^*; *elavGAL4*; *itpr^ku^* flies were generated by mating *UASitpr^+^*;*itpr^ka1091^/TM6Tb* virgin female flies and *elavGAL4*/*CyoG*; *itpr*^ug3^/*TM6Tb* male flies. Parent strains for the rescue experiments were generated using published *UASitpr^+^* (Joshi et al., 2004) and *elavGAL4* (Brand and Perrimon, 1993) *UAS Set2* (Mitra et al., 2021) strains.

### Lifespan assays

Lifespan assays were performed as described previously (Hwangbo et al., 2004; Linford et al., 2013). A set of five replicates were utilized for the three genotypes (*CS*, *itpr^ku^* and *UAS itpr*^+^; *elavGAL4*; *itpr^ku^*) respectively. Each replicate comprised of 10 flies (both males and females) per genotype. Flies were reared on standard cornflour agar media at 25^0^C. Dead flies were removed and scored every alternate day, till day 46. A set of three replicates were utilized for the following control genotypes – (i) *elav Gal4*/+; *itpr^ku^*, (ii) *UAS itpr*^+^;;*itpr^ku^*, (iii) *elavGal4*/+;*itpr^ug3^*/+, (iv) *UAS itpr*^+^/+;;*itpr^ka1091^*/+. Each replicate comprised of 10 flies (both males and females) per genotype. Similarly, to examine the rescue of lifespan with *Set2*, a set of three replicates were utilized for the following genotypes –(i) *CS*, (ii) *UASdSet2*; *itpr^ku^* (iii) *elavGal4*/*UASdSet2; itpr^ku^*, (iv) *UAS dSet2*/+;*itpr^ka1091^*/+. Each replicate comprised of 10 flies (both males and females) per genotype. Survival analysis was carried out using the Kaplan-Meier method, utilizing ‘ggsurvfit’ package in R (4.1.2). Comparison between genotypes was done using log-rank test. p-values were adjusted using Benjamini-Hochberg method to control for the false discovery rate (FDR) across multiple pairwise comparisons.

### Immunohistochemistry

Immunohistochemistry was performed as previously described (Kasturacharya et al., 2023). Briefly, adult brains were dissected in ice-cold 1xPBS and fixed with 4% paraformaldehyde for 20-25 minutes on a shaker at room temperature. Fixed brains were washed 3-4 times with PBTx (0.3% TritonX-100 in 1XPBS) after an interval of 10 minutes each. Thereafter, blocking was carried out with 5% normal goat serum (NGS) in PBTx for 2h at room temperature. Primary antibody incubation was carried out overnight at 4^0^C with primary antibodies diluted to the required concentration in 5%NGS+PBTx. The following antibodies were used: mouse monoclonal anti bruchpilot (1:150) (gift from Eric Buchner, University of Wuerzburg, Germany), rabbit anti-PolII CTD S2P (1:500, AB5095), rabbit anti-PolII CTD S5P (1:500, CST-13523S).

Post-primary antibody incubation the tissue was washed three times in PBTx at a time interval of 10 minutes each. Secondary antibodies (Goat anti-rabbit Alexa Fluor 594- Invitrogen A-11012 and Goat anti-mouse Alexa Fluor 633 -Invitrogen A21050 ) incubation was carried out for 2hrs at room temperature respectively and followed by three washings in PBTx of 10 mins each. Thereafter, two quick washes (1 min each) were done with 1xPBS and brains were incubated with DAPI for 15 minutes at room temperature, followed by 2 washes of 5 minutes each. Samples were then mounted in 70% glycerol diluted in 1xPBS. Confocal images were acquired by using the FV3000 LSM. Quantification was carried out using Fiji software.

### RNA isolation, cDNA synthesis, sequencing and analysis

Adult *Drosophila* brains from 7-8 flies (n=4) were dissected in ice cold phosphate buffered saline (PBS) from *CS* and *itpr^ku^* respectively. RNA isolation was conducted as previously described (Islam et al., 2023). Briefly, tissue was lysed with 300 µl TRIzol (Invitrogen-15596018). Chloroform (1/5^th^ of sample volume) was added to the respective tubes followed by vortexing for 15-30seconds and centrifuged at 12K rpm for 12 mins. Aqueous phase was transferred to fresh tubes, followed by addition of isopropanol (0.7 of sample volume). To facilitate RNA precipitation, samples were incubated at room temperature for 12 mins. Centrifugation was performed at 12K rpm for 12 mins. Supernatant was discarded carefully and the obtained pellet was washed with 75% ethanol. Pellet was air-dried for 10-12 mins and dissolved in nuclease free water (Genetix- PG-674). RNA integrity was examined on a Bioanalyzer (Agilent). cDNA synthesis was carried out using the SMART-Seq v4 Ultra Low Input RNA Kit (polyA tail enrichment based), following manufacturer’s protocol with 10ng RNA as input. Qubit dsDNA HS kit was used for assessing DNA concentration. 1ng of cDNA was used to generate library using Nextera XT DNA library kit (Illumina- FC-131-1024) following manufacturer’s protocol. Libraries were pooled (2nM) and sequencing reads (50bp SE) were obtained on Illumina HiSeq 2500 (1 x 50bp). Quality check of raw reads was carried out using FastQC. Sequenced reads were aligned to dm6 assembly using hisat2 (Kim et al., 2019). Sorted and indexed BAM files were used for read count (htseq-counts). The read counts output from htseq was used as an input for DESeq2 (Bioconductor-R package). Sample correlation matrix was also obtained using DESeq2 (Bioconductor-R package). Volcano plot was developed using ggplot in R ( 4.1.2). Ontology analysis was conducted using ‘clusterProfiler’ package and heatmaps were plotted using ‘ggplot2’ package in R (4.1.2).

### cDNA synthesis and quantitative PCR

Adult *Drosophila* brains from 10-15 flies (n=3) were dissected in ice cold phosphate buffered saline (PBS) from the three genotypes (*CS, itpr^ku^* and *UAS itpr*^+^; *elavGAL4*; *itpr^ku^*) respectively. RNA isolation was carried out as described above. For each replicate, 1μg of RNA was taken for cDNA synthesis using M-MLV reverse transcriptase (28025013 Invitrogen^TM^), following manufacturer’s protocol. Quantitative real time PCRs (qPCRs) were performed with PowerUp™ SYBR™ green master mix (Applied Biosystems^TM^) on QuantStudio 3 Real-Time PCR system. rp49 was taken as an internal control. Fold change of gene expression was determined relative to wild-type and was calculated as 2^−ΔΔCt^, where ΔΔCt = (Ct (target gene) − Ct (rp49))_Expt._ − (Ct (target gene) − Ct (rp49))_Control_. Sequences of PCR primers used are listed in supplementary sheet 1. One-tailed homoscedastic t-test was used to compute the p-values for examination of difference in mRNA levels between respective genotypes.

### ATAC-seq and data analysis

ATAC-seq was performed as described previously (Dhall et al., 2023). Brains were dissected from 35 adult flies, of each genotype (WT and mutant) Briefly, to isolate the nuclei, brains were dissected in pre-chilled (4°C) 1× DPBS. Tissue was lysed in 250 μL pre-chilled lysis buffer (10mM Tris pH 7.5, 10mM NaCl, 4mM KCl, 0.2% NP-40, 0.1% Tween 20, 0.01% digitonin). Samples were incubated in ice for 10 mins. Wash buffer (10mM Tris pH 7.5, 10mM NaCl, 4mM KCl and 0.1% Tween 20) was added. Suspension was passed through cell strainer (40 mm) in a new 1.5 mL DNA LoBind Eppendorf tube to remove large fragments of tissue debris. Centrifugation was carried out at 500 × *g* for 10 min at 4°C in a fixed angle microcentrifuge. Nuclei integrity was examined using DAPI staining on an aliquoted sample. Nuclei pellet was then resuspended in 25µl of 2X Tagmentation buffer (Illumina, #15027866), 16.5µl 1X PBS (phosphate buffer saline), 0.5µl 10% Tween 20, 0.5µl 1% Digitonin, 2.5µl 5 % Tn5 transposase (Illumina, catalog # 15027865). Transposition was carried out in thermomixer at 37°C for 30 min at 1,000 rpm. DNA was then isolated and purified using Ampure XP beads (2.5×). PCR amplification was carried out and libraries were generated using Nextera™ DNA CD index. qPCR was conducted to determine the optimum number of cycles followed by purification of the libraries. Libraries were pooled at equimolar quantities and subjected to high depth (∼ 40 million reads) sequencing. 2 × 100 base pair read length was used for sequencing with Illumina HiSeq 2500.

Demultiplexing of raw sequence files was carried out using bcl2fastq (v1.8). Reads were trimmed for Nextera adapters using Cutadapt (1.4.2) (Martin, 2011). Obtained reads were mapped to the reference genome (UCSC: dm6) using Bowtie 2 (Langmead and Salzberg 2012). SAMtools (Li et al., 2009) was employed to sort and convert Sam files to Bam format. Furthermore, SAMtools was used to remove PCR duplicates and mitochondrial reads (egrep -v chrM). Peak calling was performed using MACS2 (with parameters -g dm -B --SPMR -q 0.05). ‘deepTools’ was utilized to generate heatmaps. Peaks were annotated with ChIPpeakAnno (Zhu et al., 2010) and motif enrichment analysis was conducted using AME tool from MEME Suite. Peaks were also segregated into promoters and enhancers. Promoters were identified using peak annotations with ChIPpeakAnno. To identify putative enhancers, we analysed publicly available H3K27acetylation ChIP-seq from head tissues of *CS* (GSM1147473) (Roy et al., 2010). Regions with complete overlap of peaks of H3K27ac and ATAC-seq peaks (accessible regions) in *CS* were considered as putative enhancers for further analysis. The overlap between peaks of H3K27ac and ATAC-seq peaks was determined using the ‘closest’ function of bedtools v 2.31.0 with distance = 0. *Gained* and *retained* peaks were obtained using the ‘intersect’ function of bedtools v 2.31.0. High confidence peaks were obtained using bedtools v2.31.0 –u function. High confidence peaks of *CS* (n=2) and *itpr^ku^* (n=2) were used to determine the *gained* and *retained* peaks with parameters -v and -u respectively. To obtain the overlap between these DARs (*gained* and *retained*) and differentially expressed genes (DEGs)- upregulated, downregulated and unchanged genes, ‘intersect’ function of bedtools v 2.31.0 was utilized (with parameters -u -a “ATAC-seq peaks.bed” -b “gene set.bed”). Clusters were called using the k-means clustering function in ‘plotHeatmap’ tool of ‘deepTools’ suite. Motif analysis on specific clusters was done using FlyEnrichr.

### Peak width density analysis

For peak width density analysis, broad peaks were called using MACS2, keeping other parameters same as done previously for ATACseq analysis. Peaks were mapped at the promoters of upregulated, downregulated and unchanged set of genes. Width of each peak was determined from start and end position of the specific peak for *CS* and *itpr^ku^* respectively. Density was plotted using ggplot package R (4.1.2)

## Fragment density analysis

The fragment density plot for nucleosome profile was generated for downregulated genes, upregulated genes and unchanged set of genes (logFold Change > 0.5). The annotated Transcription start sites (TSS) of the genes were considered for the analysis. The alignment files (.bam) for the replicates were concatenated for the WT and the *ku* mutant respectively. R package *VplotR - plotVmat* function, was used to generate the heatmap, using library depth and sample (gene) number normalization. The plot depicts the fragment density for the genes centered along the TSS +/- 600 bp.

### Chromatin immunoprecipitation

Approximately 100 adult brains were dissected in ice cold 1XPBS and crosslinking was carried out with 1% formaldehyde (Sigma-F8775) on a rocker for 10 mins at room temperature on a horizontal shaker. Quenching was done with glycine (final concentration 125mM) for 5 mins on a horizontal shaker at room temperature. Eppendorf comprising of the100 brains was stored at -80^0^C until further processing. Dissected brains were stored at -80 ^0^C till there were approximately ∼850-1000 brains per genotype to proceed for chromatin immunoprecipitation. Chromatin immunoprecipitation was performed as described previously, with minor modifications (Islam et al., 2023). Briefly, nuclei was isolated from the dissected and fixed samples (∼800-1000 brains per genotype) using L1B buffer (10 mM HEPES/KOH pH 7.9, 85 mM KCl, 1 mM EDTA pH 8.0, 1% NP40). Samples were resuspended and incubated in L1B buffer in ice for 10 minutes. Centrifugation was carried out at 3.5K rpm for 5 mins to obtain the nuclei. Nuclei were obtained by centrifuging at 3.5K rpm for 5 mins. Nuclear lysis buffer (50 mM Tris-HCl at pH 7.4, 1% SDS, 10 mM EDTA at pH 8.0) supplemented with 1× PIC was added to the pellet and incubation was carried out on ice for 10 mins. Sonication was conducted using Diagenode biorupter for 30 cycles, with a setting of 30 Sec ON and 30 Sec OFF. The lysate was cleared by centrifugation at 12K rpm for 12 mins. 100 ug of sheared chromatin was utilized for each immunoprecipitation. Dilution Buffer (DB) (20 mM Tris-HCl pH 7.4, 100 mM NaCl, 2 mM EDTA pH 8.0, 0.5% Triton X-100) supplemented with 1X PIC was added to the sheared chromatin in 1:1.5 ratio. 1 ug of H3K36me3 antibody (abcam ab9050) was added to carry out immunoprecipitation overnight at 4^0^C. Blocked protein G Dynabeads (Invitrogen-140004D) were added (15µl for each sample) and incubated for 4hours at 4^0^C to immunoprecipitate the chromatin fragments. Thereafter, collected beads were washed using 600µl of wash buffer (20 mM Tris-HCl pH 7.4, 150 mM NaCl, 0.1% SDS, 2 mM EDTA pH 8.0, 1% Triton X-100) on a 360^0^ vertical rotor at 4^0^C. Beads were further washed using Wash buffer II (20 mM Tris-HCl pH 7.4, 500 mM NaCl, 2 mM EDTA pH 8.0, 1% Triton X-100), followed by Wash buffer III (10 mM Tris-HCl pH 7.4, 250 mM LiCl, 1% NP40, 1% Sodium Deoxycholate, 1 mM EDTA pH 8.0) and 1X TE (10 mM Tris pH 8.0, 1mM EDTA pH 8.0). Immunoprecipitated chromatin was eluted using 200µl of elution Buffer (100 mM NaHCO3, 1% SDS) for 30 mins at 37^0^C in a thermomixer. Collected supernatant was treated with 14µl NaCl (5 M) for overnight de-cross-linking at 65^0^C. Immunoprecipitated DNA was purified with phenol:chloroform:isoamyl alcohol and ethanol precipitation. DNA pellet was resuspended in 10μl of nuclease-free water (NFW) and used for ChIP-seq library preparation.

## ChIP-seq library preparation, sequencing and analysis

The library was prepared using NEBNext® Ultra™II DNA Library Preparation kit as per manufacturer’s protocol (New England Biolabs). Briefly, ∼ 10 ng of chromatin was used for end repair, T tailing and adapter ligation. Size selection was carried out using AMPure XP beads to enrich fragments from 300 to 500 bp in size. 12 pico moles of the pooled library was used for sequencing (1X50 bp) on Hiseq 2500 (Illumina Inc.). The sequenced reads were aligned with dm6 assembly using Bowtie2 (Langmead and Salzberg, 2012) with default options. Peaks were called with MACS2 (Feng et al., 2012) (with parameters -g dm -B --broad --SPMR -q 0.05). Total read counts were plotted for all H3K36me3 peaks scaling from TSS to TES for -0.5 kb and +0.5Kb windows upstream and downstream of TSS and TES respectively. ‘deepTools’ was utilized to generate heatmaps and metaprofile. To plot ChIPseq signal with respect to the basal gene expression, all genes from RNAseq were arbitrarily divided into four categories: Genes with highest expression, high expressing genes, genes with medium expression and low expressing genes. TSS and TES coordinates of these genes were taken from UCSC dm6 assembly for *CS*. ‘deepTools’ was utilized to generate heatmaps.

### Immmunoblotting

Each *Drosophila* brain was dissected in pre-chilled ice cold 1XPBS and put in 60 µl RIPA lysis buffer supplemented with 1X protease inhibitor -PIC (Sigma-Aldrich P8340) and phosphatase inhibitor (Roche- 04906845001). A total of 15-20 brains were dissected per genotype. Brains were manually crushed with a pestle and the brain tissue was homogenized and lysed immediately with thorough pipetting and vortexing. Cellular debris was removed and the supernatant was collected by centrifugation at 14000g for 15 mins. Protein samples were denatured by adding 1X protein loading dye and loaded on a gradient SDS-PAGE (5% stacking gel, followed by 6% resolving gel and 10% resolving gel). Protein transfer was carried out in Tris-glycine buffer at 25V for 2.5 hrs using 0.20μm PVDF membrane (Millipore). Membrane was blocked in 5% BSA in 1XTBST (1X Tris-Buffered Saline supplemented with 0.1% Tween 20- Sigma-Aldrich P1379) and further incubated overnight with primary antibodies for RNA PolII CTD serine 2 phosphorylation (ab5095), RNA PolII CTD serine 5 phosphorylation (CST-D9N51; 13523S) and Histone H3 (ab1791). After removal of excess antibody by stringent washes of 1XTBST, the blot was probed with HRP-conjugated secondary antibodies (Anti Rabbit HRP CST 7074 and Anti Mouse HRP CST 7076). Signal was amplified using an ECL substrate kit (Thermo Scientific™ Pierce ^TM^ Cat no.32106). Images were captured on Image Quant LAS4000.

## Gene length distribution and odds ratio analysis

To examine the length dependent transcription dysregulation in *itpr^ku^*, we visualized the distribution of gene length of significantly dysregulated and the subset of unchanged genes. Visualization was done using ‘plotly’ package in R (4.1.2). To determine the likelihood of transcription dysregulation as a function of gene length, odds ratio at 95% CI (confidence interval) was calculated using Fisher’s exact test. Gene length was categorized into <15KB and >/= 15Kb. To ascertain the odds ratio for downregulated genes, upregulated and unchanged genes were pooled into a single category. Similarly, pooling was done for calculating the odds ratio for upregulated (downregulated and unchanged -pooled) and unchanged genes (upregulated and downregulated). p-values are listed in Supp Table 7.

## Contribution

The study was conceived and designed by GH, DN and JKD. All experiments (except IHCs) were performed by JKD. IHCs were performed by NK and SKN. NGS analysis was carried out by JKD with suggestions and help from NRS. Rescue strains were developed by SKN. Brain dissections for qPCR experiments were carried out by SKN. Fragment density analysis was carried out by SS. Manuscript was written by GH, DN and JKD.

## Acknowledgements

We are grateful for Department of Biotechnology (DBT), Govt. of India (GOI) grant BT/PR28450/MED/122/166/2018, and intramural funds from NCBS-TIFR. We are thankful to Awadhesh Pandit from Next Generation Sequencing facility from NCBS for his inputs and suggestions.

## Data Deposition

The NGS data generated in this study are deposited on GEO with accessions numbers GSE271826 for RNAseq, GSE271828 for ChIPseq and GSE271833 for ATACseq.

**Supplementary Figure 1: Ontology analysis of genes significantly dysregulated in *itpr^ku^* mutant**. A) Dot plot, using clusterprofiler, showing gene ontology of all significantly dysregulated (p</= 0.05) genes in *itpr^ku^*. B) Heatmap showing log2 of mean expression of genes in *CS* and *itpr^ku^* from selected ontologies obtained from ontology analysis of downregulated genes. C) Heatmap showing log2 of mean expression of genes in *CS* and *itpr^ku^* from selected ontologies obtained from ontology analysis of upregulated genes. D) Bar plots showing relative fold change compared with expression of *Rp49* obtained from qPCR of selected genes from neuropeptide signalling pathway/insulin receptor binding and. transcription regulation (downregulated) in *CS*, *itpr^ku^*. n=3 for *ilp3*, *ilp5*, and *Neto* and n=2 for *Sp1*. One-tailed homoscedastic t-test was used to compute the p-values for examination of difference in mRNA levels between respective genotypes. p-values are as follows: ** <0.01 and ***<0.001. Specific p-values are presented in Supp Table 4.

**Supplementary Figure 2: Widespread increase in chromatin accessibility in *itpr^ku^* mutant.** A) Annotation of accessible peaks (n=2) in *CS* and *itpr^ku^* in replicate 1 and replicate 2. B) Heatmap showing the chromatin accessibility signal (read density) for ±2.5 kb windows from peak centres on promoters (left) and enhancers (right), clustered on the basis of gain of peaks, and retained/common peaks in *CS* and *itpr^ku^* for replicate 2. C) Heat maps depicting enrichment of transcription factor motifs identified on ATACseq sites of promoters and enhancers in *itpr^ku^*.

**Supplementary Figure 3: Difference in motifs of transcription factors on ATAC-seq peaks of genes sorted by cluster analysis** A) Metaprofile of chromatin accessibility signal (read density) from replicate 2 of ATACseq on upregulated, downregulated and unchanged (log2 fold change between -0.02 to +0.02 and p-value >/= 0.05) set of genes in *CS* and *itpr^ku^*. The *x*-axis presents genomic distance and the *y*-axis represents peak enrichment. B) Metaprofile of chromatin accessibility signal (read density) from replicate 2 on promoter regions (-0.5 to +0.5Kb from TSS) of upregulated, downregulated and unchanged (log2 fold change between -0.02 to +0.02 and p-value >/= 0.05) set of genes in *CS* and *itpr^ku^*. The *x*-axis presents genomic distance and the *y*-axis represents peak enrichment. C) Metaprofile of chromatin accessibility signal (read density) on enhancers closest to upregulated, downregulated and unchanged (log2 fold change between -0.02 to +0.02 and p-value >/= 0.05) set of genes respectively in *CS* and *itpr^ku^* in replicate 1 and replicate 2 The *x*-axis presents genomic distance and the *y*-axis represents peak enrichment. D and E) Density plot showing an increase in the width of ATACseq peaks in downregulated set of genes in *itpr^ku^* in replicate 1 (shown in D) with a similar trend in replicate 2 (shown in E). F) Metaprofile showing increase in chromatin accessibility signal on clusters of upregulated genes, obtained using k-means clustering. G) Motif analysis using Flyenrichr, on set of genes obtained in cluster 2 of upregulated genes. H) Metaprofile showing increase in chromatin accessibility signal on clusters of unchanged genes, obtained using k-means clustering. I) Motif analysis using Flyenrichr, on unchanged set of genes obtained in cluster 1.

**Supplementary Figure 4: Ontology analysis of longer downregulated genes.** Ontology plot using cluster profiler for downregulated genes >/=15Kb.

## Notes

### Competing Interest Statement

The authors have declared no competing interest.

